# Spreading out: Extensive intraspecific variation in mycelial network morphology in *Neurospora crassa*

**DOI:** 10.64898/2026.12.03.771106

**Authors:** Ville V. Nieminen, Nerea Abrego, Mark D. Fricker, Ilkka Kronholm, Carlos A. Aguilar-Trigueros

**Affiliations:** Department of Biological and Environmental Science, University of Jyväskylä, Jyväskylä, Finland; Department of Biology, University of Oxford, Oxford, UK; Center Synergy of Systems (Synosys), Center for Interdisciplinary Digital Sciences, Technische Universität Dresden, Dresden, Germany

**Keywords:** Functional traits, *Neurospora crassa*, intraspecific trait variation, mycelium, mycelial network

## Abstract

Understanding the magnitude and genetic drivers of intraspecific trait variation (ITV) is fundamental to predicting ecological function and evolutionary dynamics. Yet ITV is poorly characterized across the fungal kingdom, in part because many of the functional traits mediating fungal responses to their environment remain difficult to quantify. For filamentous fungi, mycelial network architecture dictates how fungi forage for resources and interact their environment, making network traits promising candidates for functional traits. Here, we quantified intraspecific variation in mycelial network traits of the model filamentous fungus *Neurospora crassa*. We phenotyped the mycelial networks of 118 distinct wild-type strains by quantifying multiple architectural traits to estimate the fraction of phenotypic variance explained by genotype. Results revealed pronounced trait-specific differences explained by genotype identity. Among all traits measured, traits related to hyphal level morphology and mycelial density showed the strongest ITV which at the same time strongly correlated with genotype. Mycelial density emerges from a combination of branching and anastomosis dynamics, processes that are likely controlled by many genes. Together, our results provide the first large-scale quantification of genetic control over mycelial network traits in a model fungus and establish hyphal level morphology and mycelial density as relevant, genetically encoded traits for fungal foraging behavior.

## Introduction

Intraspecific trait variation (ITV) shapes the fitness and interactions of individuals and populations, making it central to ecological and evolutionary processes. This variation describes the phenotypic differences upon which processes such as environmental filtering and natural selection act. ITV is also central to understanding biodiversity–ecosystem functioning relationships, as it can approach or exceed interspecific variation (Des Roches et al. 2018, Mimura et al. 2017, Violle et al. 2012, Taylor et al. 2017) and thus influence how species turnover translates into functional change. To fully understand the implications of ITV for these ecological and evolutionary processes, it is essential to determine the extent to which phenotypic variation corresponds to genotypic differences. Thus, quantifying ITV and understanding its genetic basis is fundamental to predicting ecological and evolutionary responses to environmental change (Des Roches et al. 2018, Mimura et al. 2017).

While ITV has been extensively studied in animals and plants, particularly for functional traits, it remains poorly characterized in microbial taxa such as fungi. For animals, large body of literature exists about traits related to body size (Classen et al. 2017, Zheng et al. 2023) and behavior (Milles et al. 2020, Moiron et al. 2020, Villegas-Ríos et al. 2017), and for plants about traits related to resource use efficiency (Westerband et al. 2021, de Bello 2025). The lack of ITV knowledge in the fungal kingdom represents a major gap in ecological research. Fungi are major drivers of ecosystem functioning, mediating carbon and nutrient cycling across plant–soil–atmosphere interfaces. Fungi also form diverse symbiotic or parasitic associations with plants and animals (Case et al. 2025). Furthermore, compared with other organism groups, fungal ITV may be expected to be greater (Aguilar-Trigueros et al. 2025). Addressing this gap therefore requires prioritizing fungal traits with functional consequences that can link variation within species to their ecological roles and effects on ecosystem processes (Aguilar-Trigueros et al. 2015, Abrego et al. 2017, Dawson et al. 2018).

To date, studies of fungal ITV have largely focused on reproductive traits such as spores (van den Brule et al. 2022) and fruiting bodies (Dawson & Jönsson 2020, Jenssen et al. 2022), or within species variation effects on plant performance in mycorrhizal fungi (Hazard et al. 2017, Schoen et al. 2021, Stahlnut et al. 2023, Taylor et al. 2017). Although these studies provide evidence of the magnitude of intraspecific variation in fungi, their functional scope remains limited. Spore traits primarily inform reproductive and dispersal strategies while fruiting-body traits apply only to the fraction of fungal diversity that produce them (Chaudhary et al. 2025). Likewise, variation in host responses is restricted to mycorrhizal fungi and provides limited insight into the actual traits underlying that variation.

Mycelial traits, in contrast, have broader functional relevance because they mediate fungal interactions with the environment and reflect strategies for growth and metabolism. Mycelium is the interconnected tubular network made up of hyphae which allows the transport of nutrients and organelles within the fungal organism (Fricker et al. 2017). Given the complexity of this structure and the multiple functions it performs, no single trait can capture its morphological and functional variation. Mycelial variation encompasses both network-level architecture and the properties of the individual hyphae from which the network emerges. At the network level, morphology can be described along a guerrilla–phalanx continuum, ranging from sparse, exploratory networks suited to patchy resources to dense, highly connected networks that exploit resources more locally (Aleklett et al. 2021, Aguilar-Trigueros et al. 2022). At the hyphal level, the length and width of these hyphae constrain the efficiency of nutrient transport, and thus, this information can be used to predict the transport capacity of nutrient flow within networks (Aguilar-Trigueros et al. 2022). Mycelial density affects the overall network connectivity, altering the routes for resource transport within the network (Aguilar-Trigueros & Frew 2025). It relates to the resiliency of the network against removal by fungal grazers or physical damage (Fricker et al. 2017, Aguilar-Trigueros et al. 2025).

ITV in mycelial traits could be driven by several mechanisms. On the one hand, the variation in mycelial network traits explained by genetic differences is expected to be high as fungi are extremely genetically diverse (Heitman 2025). On the other hand, fungi are also expected to have high phenotypic plasticity (Alster et al. 2021, Kronholm et al. 2016, Slepecky & Starmer 2009) as especially soil ecosystems are highly heterogeneous environments. Thus, soil fungi would need to be able to adjust their morphology to grow towards sparsely distributed nutrient resources while following the environmental gradient constraints. From an evolutionary perspective, it has been shown that it is evolutionary adaptive to grow as an interconnected network with continuous cytoplasm to acquire sparsely distributed nutrient resources which abundance and quality vary (Heaton et al. 2020). However, most knowledge on the interplay between genetic-to-environmental control of mycelial network traits remains speculative. Therefore, estimating whether differences in mycelial network traits are explained by genetic variation remains unresolved.

Despite their functional relevance, ITV in mycelial morphology remains largely uncharacterized, partly because quantifying this variation and disentangling its underlying causes in natural mycelial networks is technically challenging. Mycelial networks are complex systems that grow in an environment that is difficult to monitor, e.g. soil or wood. Hyphae are mostly translucent, few micrometers thick, and branch within a 3D matrix. This is why few established protocols exist that could measure directly network characteristics in the soil matrix. The existing protocols are restricted to small volumes (Loeppmann et al. 2023), or soil proxies that offer limited capacity to measure the whole network connectivity (Aleklett et al. 2021). As a result, methods that measure mycelial networks under conditions which simulate exploration behavior and morphology in 2D systems have emerged as viable solutions to capture mycelial network architecture. These methods have successfully been applied to saprotrophic and mycorrhizal fungi (Aguilar-Trigueros et al. 2025, Oyarte et al. 2025, Bisot et al. 2026). Particularly, this kind of methodology is well suited to uncover genotype level variation of network traits as they are analogous to common garden experiments (de Villemereuil et al. 2016), where distinct phenotypes can be observed across individuals of different genotypes under common conditions.

In this study, we combine a 2D system approach with high-resolution light microscopy and image processing algorithms to characterize mycelial network phenotypes. To investigate the genetic component of ITV in mycelial network architecture, we quantified trait variation across 120 wild type genotypically distinct strains of the model organism *Neurospora crassa*. Beyond its fast growth and clonal reproduction, *N. crassa* has a well characterized genome and extensive collections of genetically distinct wild-type strains and mutants, which enable large-scale phenotypic analyses that directly link mycelial trait variation to genotype differences. Here, we measured 23 mycelial network traits across these genotypes representing various aspects of the mycelial functions: hyphal level morphology and its heterogeneity, spatial occupancy, predicted transport efficiency, and robustness of the network against damage (Table 1). We expect some level of genotype-driven variation in network morphology as it is known that several traits related to hyphal development are genetically regulated. However, the impact of those effects that scale up to changes in mycelial network architecture have not been measured.

**Table 1.** Estimated mycelial network traits in this study and their hypothesized biological functions.

| Trait Type | Trait | Biological functions |
|---|---|---|
| Hyphal level morphology | 1) Median length of primary hyphae<br>2) Median length of secondary hyphae<br>3) Median width of primary hyphae<br>4) Median width of secondary hyphae<br>5) Branching angle | Size and shape of the hyphae. Affects how resources are explored and how connections within network are formed |
| Network heterogeneity | 6) Skewness in length of hyphae<br>7) Skewness in width of hyphae | Variation in how fungi build mycelia within the network. Affects how resource use is distributed |
| Spatial occupancy | 8) Colony circularity<br>9) Hyphal length per unit of area<br>10) The number of loops formed<br>11) Total mycelial area<br>12) Total growth rate of mycelial area per min<br>13) Ratio of total mycelial volume to mycelial volume of primary hyphae | Occupied mycelial area for resource use and the extent of network interconnection |
| Transport efficiency | 14) Predicted transport efficiency from center to tips<br>15) Predicted transport efficiency through the network<br>16) Skewness of expected transport efficiency | Estimated average transport capacity through mycelia and its variation with the network. Affects how efficiently nutrients, organelles and secondary metabolites are transported within mycelia |
| Robustness to damage | 17) Robustness of primary hyphae<br>18) Robustness of network to random damage<br>19) Variation in robustness to random damage<br>20) Robustness of thin hyphae<br>21) Robustness of thick hyphae<br>22) Robustness of short hyphae<br>23) Robustness of long hyphae | Predicted robustness to removal of mycelia of the network. Affects how well mycelia stays connected after parts of it are removed due to fungal grazers or physical damage |

By quantifying intraspecific variation across a broad suite of mycelial network traits across these strains of *N. crassa*, we aim to determine whether this variation is consistently associated with genotype identity. Such associations would indicate that ITV of mycelial network phenotypes are predictable from genotypes, whereas their absence would indicate that variation is largely independent of genotype identity. More broadly, strong genotype-associated variation would support the use of mycelial traits as predictable functional attributes of fungal genotypes, whereas weak genotype associations would limit their ability to link fungal genotype identity to ecological strategies and functions.

## Methods

### Culturing of *Neurospora crassa* strains

Wild type strains of *N. crassa* were acquired from the Fungal Genetics Stock Center (McCluskey et al. 2010). These strains were collected from Louisiana (USA), the Caribbean, and Central America, in total 118 wild-type isolates (Räsänen et al. 2024). Strains were maintained in the stock culture collection of Ilkka Kronholm at the University of Jyväskylä at -20 °C.

The strains were transferred from slant vials to petri dishes that contained 8 ml Vogel’s Medium (Metzenberg 2003), with 1.5% sucrose and 1.5% agar, and were then transferred to an incubator ILP-12 (Jeio Tech, Seoul, South Korea) at 20 °C to grow for approximately 24 h. For each strain, three clonal replicates were transferred to 3 cm petri dishes containing 800 μl of 2% agar and cellophane film (Thermo Fisher Scientific, Carlsbad, USA) on the top of the agar layer. The cellophane layer was added to restrict mycelial growth in two dimensions. This facilitates image processing and reduces overestimation of hyphal crosses (Oyarte Galvez et al. 2025). Strain clones were grown on average 20 hours (between 17-24 hours) in the incubator at 20 °C before image acquisition.

### Collection and quantification of mycelial network data

Images of foraging mycelia were taken with transmission light microscope Leica DMi8 and its associated processing software LAS X (Leica Microsystems, Wetzlar, Germany). Images were processed with the image processing software “FungalNetworkAnalysis” in the MatLab environment (Aguilar-Trigueros et al. 2022). This software contains a series of image processing algorithms to distinguish hyphal tissue from the background, estimate length and width of hyphal segment, and measure the overall connectivity of the mycelial network. Briefly, these algorithms include image background correction, network enhancement, segmentation, skeletonization, width estimation, and network graph representation. One half of the network was chosen for all the images in the analysis workflow (Figure 1) as it was not always possible to process the whole network, for example due to the scratches in the background and heavy sporulation. While this approach can cause bias for mycelia with asymmetric morphology, in our case, the shape of *N. crassa* colonies was symmetrical with only few exceptions. Furthermore, as the choice of image processing algorithms may influence the outcome, we tested different combinations of algorithms. Our results showed consistent results across the whole dataset. The summary estimates of mycelial network morphology trait values based on network graphs were then calculated in R software (R Core Team 2019).

**Figure 1.**
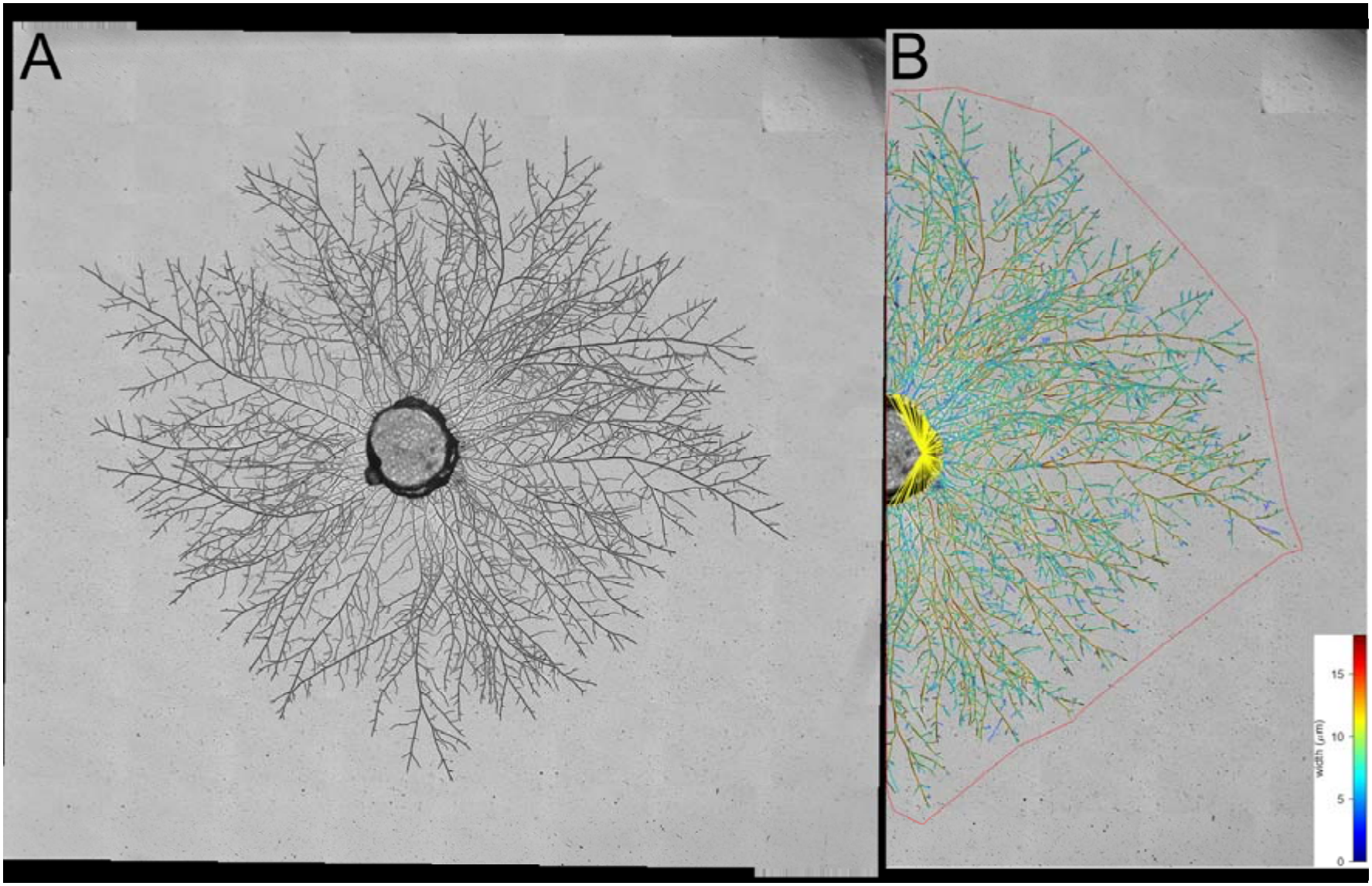
A) Microscopy image of strain FGSC#3210 of *N. crassa* growing on agar plate on the top of cellophane layer, after inoculation by a Vogel’s medium agar plug at the center of the plate. B) Same image but color coded based on hyphal thickness distribution.

### Measured mycelial network traits

Mycelial network is a complex structure consisting of a population of semi-independent hyphal segments. As hyphae branch, they form an interconnected network linked to the initial nutrient source (in our case, the inoculate source) to sustain growth while hyphal tips forage for resources in surrounding environment. As such, we measured different traits, which encapsulate the different patterns and functions of mycelial network morphology. We measured hyphal level morphology (e.g. length, width, branching angle), network heterogeneity, spatial occupancy (mycelial density, hyphal loop density, investment on secondary hyphae, mycelial area growth rate), predicted transport efficiency, and predicted robustness of the network against damage. This resulted in 23 mycelial network trait metrics representing different biological functions (Table 1).

### Statistical analysis

To evaluate the extent of variation in the mycelial network traits attributed to genotypes identity, partial redundancy analysis (pRDA) was conducted using “rda” function from the R package “vegan” (Oksanen et al 2026). As the total growth time across genotypes was not constant when the images were taken, we also included growth time as a conditional covariate in the pRDA analysis. In the pRDA pipeline, trait values are first standardized, after which the effect of growth time is removed. A multivariate multiple linear regression is then applied, followed by a principal component analysis (PCA) to the fitted trait values to derive constrained ordination axes which represent the effect of genotype on traits after controlling growth time. The resulting RDA biplot illustrates variation among genotypes in multivariate trait space and how individual traits contribute to genotype-specific differences.

To statistically test how genotype identity and growth time condition affect variation in mycelial network traits, we used permutational multivariate analysis of variance (PERMANOVA) using the R package “vegan” (Oksanen et al 2026). In the PERMANOVA analyses, the Euclidean distance measure, marginal sum of squares, and 999 permutations were used.

To estimate genetic variance components for each trait and the genetic correlations for trait combinations, we used a Bayesian mixed multivariate model. However, it was not possible to estimate posterior distributions for all traits in such a complex model. Therefore, we only selected traits that represent more proximal physical characteristics (hyphal level morphology, network heterogeneity, and spatial occupancy) while transport efficiency and robustness traits were not included as they are more distal physical characteristics that are mathematically derived from all the other traits.

Bayesian analysis was performed with the R package “brms” version 2.23.0 (Bürkner 2017) which utilizes Stan language to implement the model. Posterior distributions were estimated with Hamiltonian Monte Carlo sampling. The convergence of MCMC chains was validated by trace plots and R summary values. For all parameters, the 95% highest posterior density (HPD) interval was calculated to estimate the most plausible range of the estimated values.

### The estimation of variance, covariance and correlation

The genetic variance components were estimated in the mixed multivariate model where growth time was included as fixed effect and the genetic correlations across all correlation pairs as random effects. To be able to compare genetic or environmental variance among the different traits, the traits were scaled by dividing each observation with the mean of that trait.

Weakly informative priors following half Student’s t-distribution with three degrees of freedom, and location and scale parameter corresponding to the trait were used. The prior for each standard deviation in the model was σ ∼ hT(3, 0, 2.5), and a lkj prior (McElreath 2015) was used for the correlation matrices: **R***_R_*, **R***_G_* ∼ LKJ (1). This resulted in a weakly informative prior, with some regularization to improve model convergence. In MCMC estimation, four parallel chains were run with a warmup period of 1000 iterations, followed by 5 000 iterations of sampling, and thinning was set to two. No issues with convergence of chains were detected based on the trace plots and R values, as R was 1 for all estimated parameters.

### Quantitative genetics

Broad-sense heritability was estimated for selected mycelial network morphology traits, calculated as 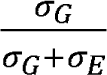. Since we are analyzing clones, the genetic variance component is composed of additive variance and epistatic variance (Lynch and Walsh 1998). While genetic variance can also include a dominance variance component, *N. crassa* is haploid, so dominance does not exist in our case. In principle, it is possible that some of the strains are heterokaryotic but based on earlier studies on these strains there is no evidence of heterokaryotic regions from genetic markers (Räsänen et al. 2024). Separating epistatic variance from the additive component would have required crossing experiments which were out of scope of our study. However, empirical studies have shown that additive variance explains most of the genetic variation (Hill et al. 2008, Bloom et al. 2015).

The **G**-matrix was used to estimate genetic correlations and covariances for different traits. To assess which traits drive genetic variation among genotypes, the principal component analysis (PCA) of the **G**-matrix was performed. To consider the uncertainty in the eigen decomposition, the **G**-matrix was constructed for each posterior sample, and decomposition was performed for each **G**-matrix. Eigenvector signs were aligned based on the mean posterior **G**-matrix to prevent sign switching. The posterior distributions for the proportion of variance and loadings were then obtained for each component.

## Results

### Variation and relationships among *N. crassa* mycelial network traits

Genotype identity significantly influenced variation in mycelial network traits (PERMANOVA: p<0.001, Table S2). The growth time also had a statistically significant effect (PERMANOVA: p<0.05, Table S2). Redundancy analysis of mycelial network traits showed that the first two axes accounted for 38.9% and 25.6% of the total variation (Figure 2). The variation in the first RDA axis was mostly explained by traits related to the spatial occupancy (mycelial density, hyphal loop density, investment on secondary hyphae, mycelial area growth rate), and hyphal length. The variation in the second RDA axis was mostly explained by traits related to the hyphal width, robustness of hyphal width, and transport efficiency (Figure 2).

**Figure 2.**
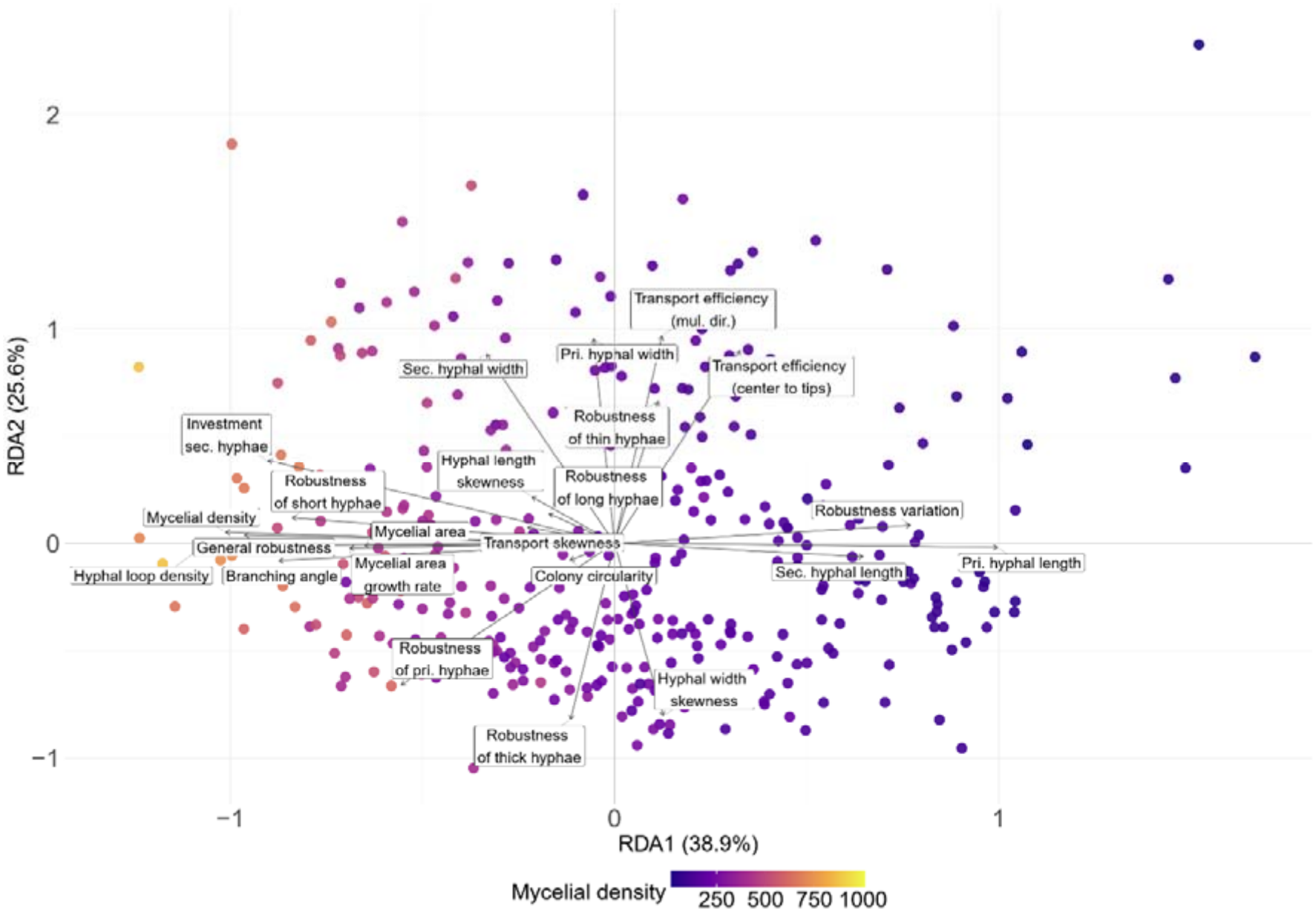
Partial redundancy analysis (pRDA) for *N. crassa* mycelial network traits. The dots represent strain replicates (clones). The length of the arrows represents the strength of the associations of each trait with the ordination axes, and their direction indicates the direction of increasing trait values.

### Genotypic effects on mycelial network trait variation

Overall, mycelial network traits exhibited considerable heritability, the heritability was in a range from 0.41 to 0.77 for all traits (Figure 3A), except for colony circularity that had a low heritability of 0.07. When traits were divided into hyphal level morphology, network heterogeneity, and spatial occupancy, network heterogeneity had slightly lower heritability (Figure 3A). Overall, these results show that most of the variation observed in our experiment is due to genetic variation. Accordingly, branching angle, spatial occupancy traits, width metrics, and primary hyphal length exhibited significantly higher genetic variance compared to residual variance as the 95% HPD intervals of genetic and residual variances did not overlap (Figure 3B).

**Figure 3.**
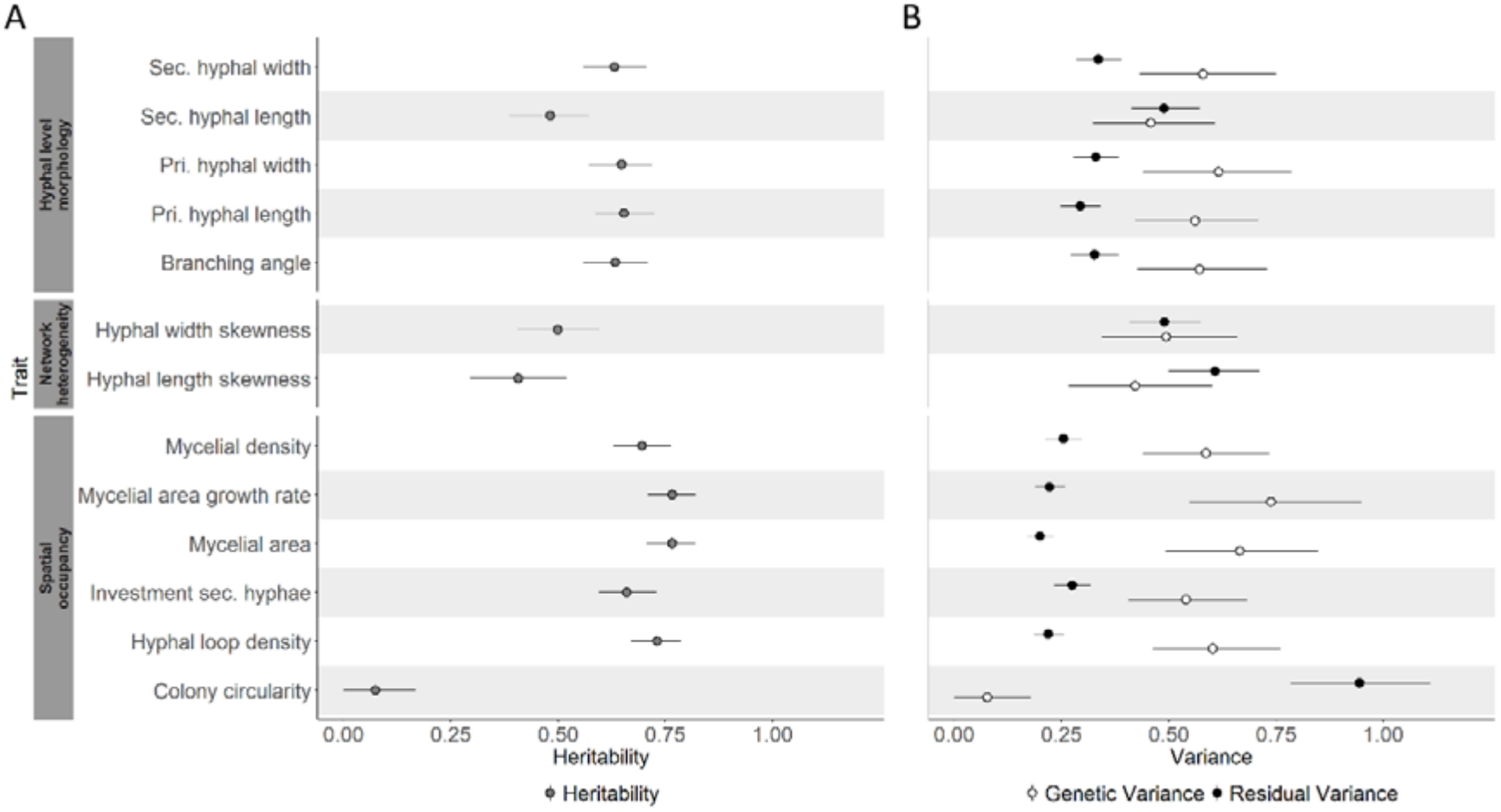
(A) Heritability of each mycelial network trait, with means represented by gray circles and associated 95% highest posterior density (HPD) intervals, (B) genetic and residual variances for each scaled mycelial network trait, means represented by white circles and black circles, respectively, and associated 95% HPD intervals.

### Genetic correlations among mycelial network traits

To examine whether variation in certain traits can be explained by common genetic variation, we estimated genetic correlation among the traits. Traits related to spatial occupancy (i.e., mycelial density, hyphal loop density, and investment on the secondary hyphae) were from moderately to strongly positively correlated (0.37– 0.99) with each other and with branching angle (0.2–0.84) (Figure 4). Hyphal length was negatively correlated with mycelial network density metrics and branching angle, ranging from 0.15 to 0.93. That is, mycelial networks which were denser had overall shorter hyphal segments. Hyphal width was negatively correlated with the hyphal width skewness, 0.76 and 0.77 for primary and secondary hyphae, respectively (Figure 4). That is, the thicker on average the hyphae of the network, the more even the distribution of the hyphal width. In contrast, networks that are composed of mostly thin hyphae exhibited some extremely thick segments. Also, primary and secondary hyphal lengths were strongly correlated (0.74). It is likely that variation in length is mostly controlled by the same genes as the primary and secondary hyphae. The hyphal width estimates had similarly strong correlation (0.94) so it is likely that hyphal width is also controlled by the same genes. However, variation in the length and width can be controlled by different genes as the length and width traits are not correlated.

**Figure 4.**
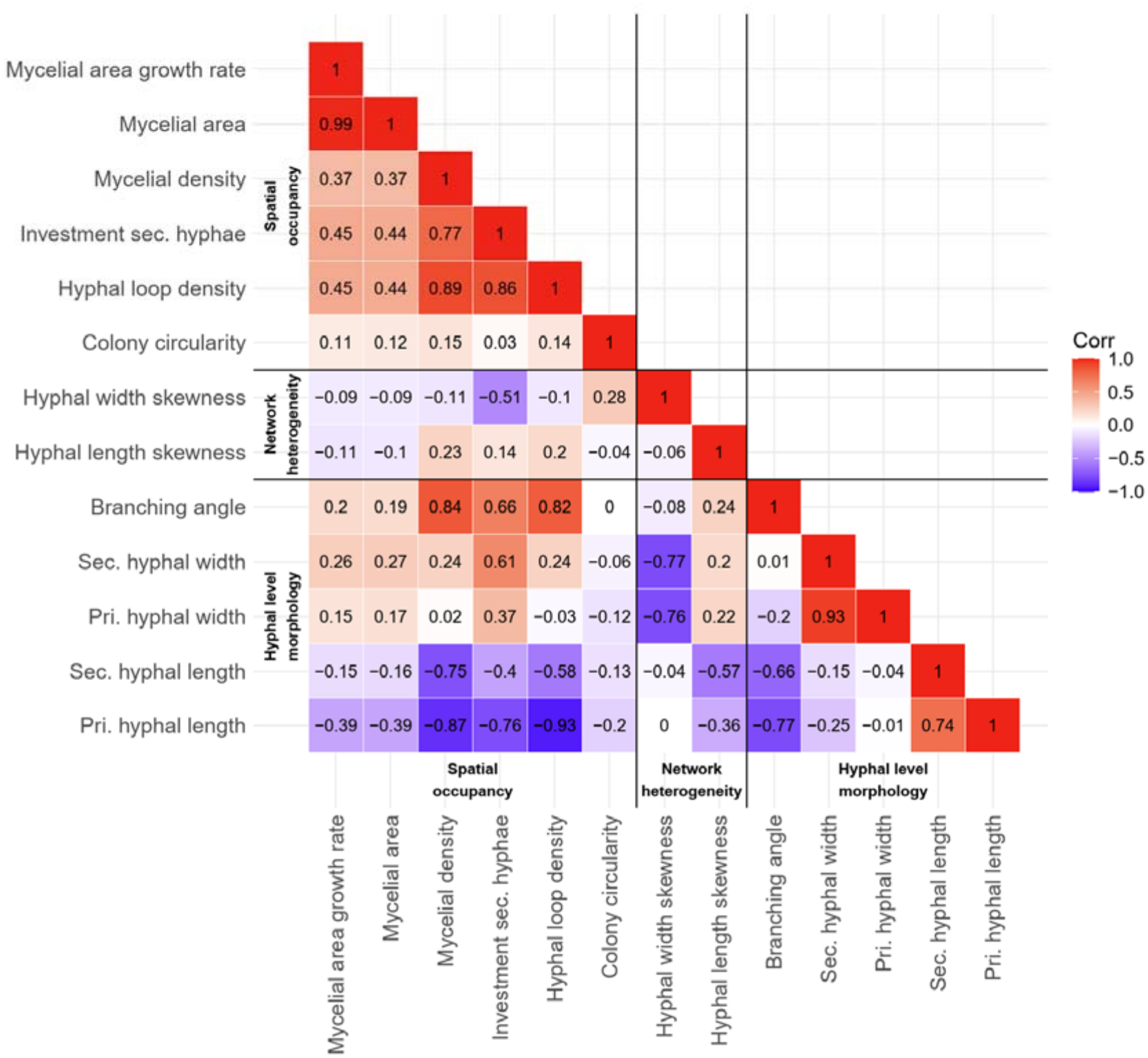
Genetic correlations for the mycelial network traits of hyphal level morphology, network heterogeneity, and spatial occupancy, estimated from the multivariate model.

The principal component analysis on the G-matrix uncovered that the genetic variation among genotypes was concentrated in two major axes: the first component (PC1) explained 67% (55–78%) and the second component (PC2) 20% (12–31%) of the variance. The remaining principal components explained 13% of the variance (Figure 5A).

**Figure 5.**
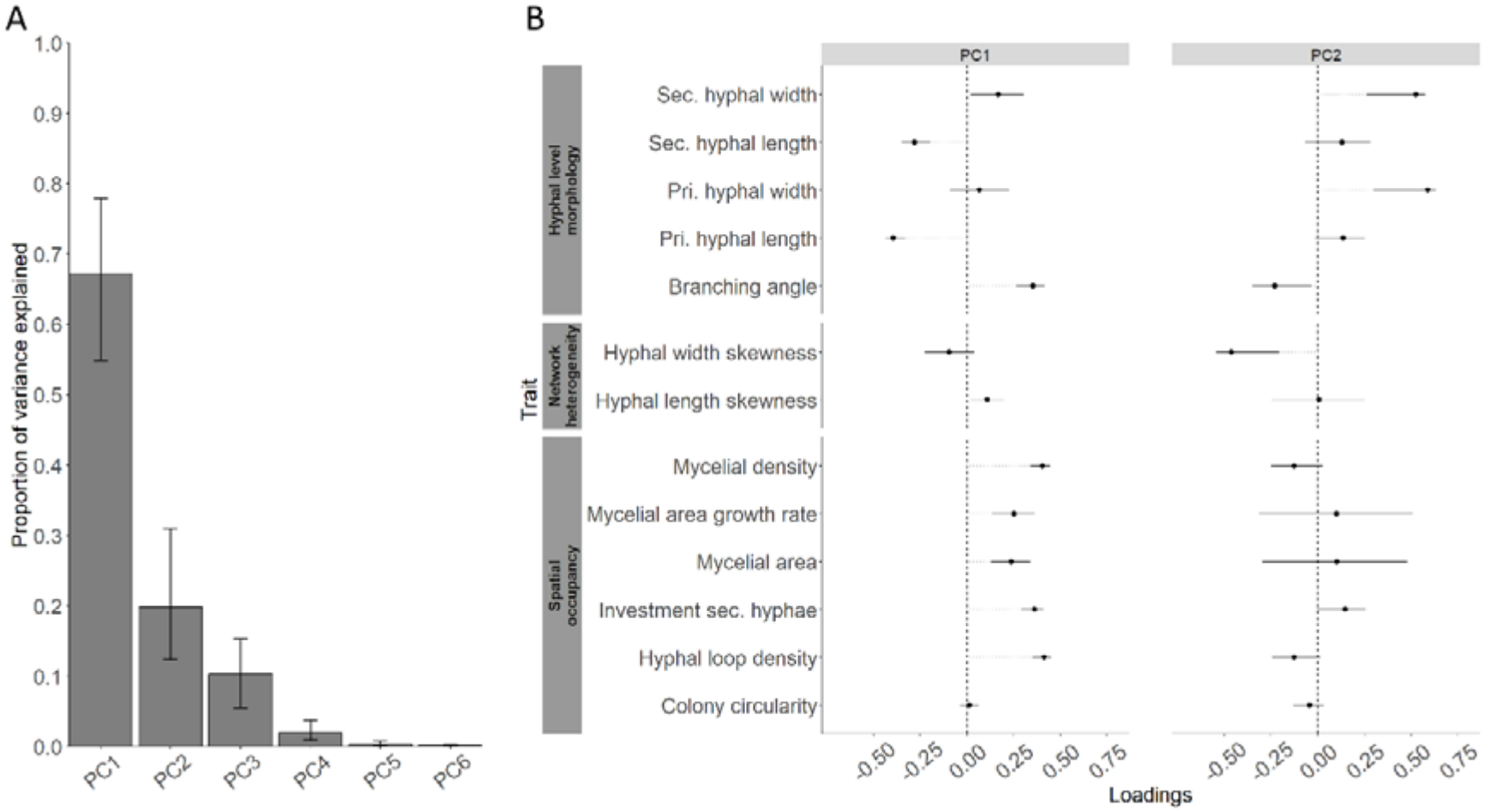
(A) Proportion of variance explained by each principal component of the G-matrix, with 95% highest posterior density (HPD) intervals. (B) Loadings of each mycelial network trait on the PC1 and PC2 axes, shown as means and 95% HPD intervals.

The differences in the network morphology between distinct *N. crassa* genotypes were mostly explained by mycelial network density traits (mycelial density, hyphal loop density, investment on the secondary hyphae, and mycelial area growth rate) or hyphal level morphology (branching angle and hyphal length) based on the loadings on the PC1 axis (Figure 5A) which supports the results with heritability and genetic variance. The loadings related to the density traits and branching angle consistently had a negative effect without sign changes on PC1 axis, and the loadings of hyphal length metrics had a positive effect on PC1. This indicates that mycelial density and hyphal length traits are negatively correlated. In the case of the PC2 axis, the loadings of hyphal width metrics had a positive effect, whereas the loadings of hyphal width skewness were negatively correlated with the PC2 axis (Figure 5B).

## Discussion

### Extensive ITV in mycelial networks

Our study shows that intraspecific variation (ITV) in *N. crassa* mycelial network traits was extensive, with genotype-driven differences detected across nearly all measured traits. For most traits, genotype accounted for a larger proportion of the observed variation than residual sources, resulting in high heritability estimates. Secondary hyphal length and network heterogeneity metrics showed slightly more moderate heritability, and colony circularity showed the weakest genotype-associated variation. As we discuss below, this strong genotype-associated variation in spatial occupancy traits suggests that fungal foraging strategies have potential to respond to selection, highlighting the need to better understand the ecological and evolutionary processes underlying this variation.

### Ecological and evolutionary implications behind genotype-driven ITV in mycelial network traits

Genotype-driven ITV differences and estimated heritability across network traits— from high in spatial occupancy traits to low in colony circularity—suggests that these traits may differ in their potential to respond to selection. In general, low heritability is commonly observed in traits that are closely linked to fitness (Price & Schluter 1991, Hoffmann et al. 2016) as such traits may be constrained to a narrow range of values that maintain optimal fitness. In such cases, deviation from these narrow ranges may result in sub-optimal performance and will not be maintained. For example, life-history traits such as lifespan, which directly affect survival and reproduction, often show less variation among genotypes relative to environmental variation and consequently lower heritability (Price & Schluter 1991). In contrast, morphological traits often show greater variation across genotypes resulting in high heritability, suggesting differences may represent different strategies and optima (Price & Schluter 1991). However, this relationship is not clear-cut, as substantial additive genetic variance can persist in life-history traits when they are influenced by the underlying morphology (Price & Schluter 1991).

While we can’t evaluate the fitness consequences of the traits measured directly, it is possible that these traits impact fitness in several ways. For example, the mycelium itself is a morphological entity that is involved in both the foraging of resources and expanding to new locations to start asexual or sexual reproduction. As such, the low heritability observed in colony circularity may suggest fitness optimum for *N. crassa* (Figure 3). Circularity, which measures how closely the colony grows as a perfect circle, was consistently high across genotypes. This pattern indicates that as the network expands, it maintains a symmetric growth across the area occupied, consistent with the claims that circularity is a defining feature in the establishment of fungal colonies in 2D surfaces (Silva-Santiago et al. 2026). Ecologically, symmetric expansion may provide an efficient strategy for exploring resources when these are equally likely to occur in all directions. At the same time, the weak differentiation among genotypes meant that a relatively large proportion of variation in circularity was attributed to random variation, suggesting that this trait may be particularly responsive to environmental or other non-genetic sources of variation. The maintenance of symmetric density in *N. crassa* may reflect its copiotrophic strategy. It is known that *N. crassa* tends to grow after forest fires (Jacobson et al. 2004); conditions that create nutrient-rich and homogenous resource patches where there is a pressure for the fungi to quickly acquire resources and then start spore production referred to as the bang-bang life history strategy (Gilchrist et al. 2006).

For traits showing high ITV among genotypes, covariation may reveal underlying co-dependencies and functional trade-offs. Hyphal branching angle, for example, was strongly correlated with spatial occupancy traits. Wider branching angles increase separation among offspring hyphae, potentially reducing overlap and allowing subsequent branches to occupy space more evenly, thereby promoting denser networks and more uniform resource exploration. Within the observed range of variation, denser networks were also more robust to damage. However, the persistence of sparser *N. crassa* genotypes could suggest costs of increasing density or alternative benefits of sparse architecture. These genotypes produced longer hyphae, consistent with a strategy of greater investment in exploratory growth toward sparsely distributed resources. Denser networks may also entail greater metabolic resources for their construction. Together, these patterns may suggest that the phalanx–guerrilla continuum, previously described across fungal species, may also operate within species (Aleklett et al. 2021). Although *N. crassa* was predominantly phalanx-like, the presence of phenotypes which exhibited sparser and longer hyphae opens the possibility that populations could shift along this continuum under different selective pressures.

Because mycelial density reflects resource allocation to vegetative growth, the genotype-driven ITV we observed may reflect broader fungal life-history strategies, beyond their consequences for exploration, transport, and robustness. For example, network density may be trade-off with overall lifespan and maturation. A well-known pattern in life-history theory is that when mortality rates are constantly high in the habitat due to external factors, organisms develop faster, have smaller body size, and have earlier reproductive cycles (Stearns 2000). Thus, if sparser phenotypes tend to inhabit harsher environments, they may also exhibit higher spore production and shorter lifespan. While genotypes with denser mycelia would have longer life span compared to sparser genotypes. Finally, it could be that some of the sparser phenotypes indicate deleterious genetic variation that reduces investment in vegetative growth, as mutations affecting cellular function can result in impaired growth phenotypes in *N. crassa* (Bezmenova et al 2020). However, distinguishing such effects from alternative adaptive growth strategies will require direct measurements of fitness.

Further studies incorporating traits that capture other components of vegetative growth and reproduction are needed to determine how ITV in mycelial density across genotypes integrates into broader changes in life-history strategies. Mycelial density is an important axis of vegetative investment that may trade-off with resource allocation to reproduction. Experimental evidence indicates that other vegetative growth traits, such as colony extension rate, do not trade off with sporulation in *N. crassa*, at least across contrasting substrate environments (Anderson et al. 2019). However, we found mycelial density to be independent of colony extension rate, suggesting that these two dimensions of vegetative growth may vary independently with reproductive investment. For example, greater investment in dense mycelial networks could trade-off with spore output or size. Previous research has shown negative relationships between spore size and spore output across wood-inhabiting and mycorrhizal fungal species (Norros et al. 2023, Aguilar-Trigueros et al. 2019), but how these reproductive traits relate to mycelial network morphology remains unknown. Integrating these dimensions could reveal broader life-history syndromes associated with different fungal ecologies, as there is evidence that reproductive traits already differ among trophic strategies such as saprotrophic and ectomycorrhizal fungi (Calhim et al. 2018). For example, saprotrophic fungi tend to produce smaller fruiting bodies than ectomycorrhizal fungi (Bässler et al. 2015). Although *N. crassa* does not produce large fruiting bodies during its sexual cycle, comparable variation in mycelial density occurs in fungi that do, such as *Phanerochaete ventulina* (Aguilar-Trigueros et al. 2022), raising the possibility that investment in larger or denser mycelial networks may covary with investment in reproductive structures.

### Mechanisms behind genetic variation in mycelial network traits

High genotype driven ITV in spatial occupancy traits is most likely explained by the polygenic architecture behind these traits. Spatial occupancy captures differences in branching patterns and anastomoses rates (i.e. cell fusion between hyphae), properties that are controlled by distinct genes. Overall, mycelial density species-specific differences have been demonstrated (Avio et al. 2006, Chagnon 2014, Giovannetti et al. 2015, Glass 2004) further increasing the potential of anastomosis for emergent distinctive architectures across species with strong genetic regulation. There is also a diversity of genes regulating hyphal branching (Harris 2025), where knock out of single genes can alter branching patterns (Gavric & Griffiths 2003, Watters et al. 2011). This suggests that branching may be subject to natural selection and thus, producing species or lineage-specific differences. As *N. crassa* is haploid, the effects of variation in any genetic makeup will be directly exhibited in its phenotype. In previous studies, it has been found that several genes contribute to the anastomosis in *N. crassa* (Fu et al. 2011). It is most plausible that most of the genetic variation is explained by additive components instead of interplay of epistatic genes, as it is generally known based on empirical studies that additive effects explain most of the variation instead of epistatic effects (Hill et al. 2008, Bloom et al. 2015).

Our results align with evidence for strong genetic control of other fungal morphological and life-history traits. For example, many genes are known to affect asexual spore production, i.e. conidiation, by affecting the initiation and formation of conidia in ascomycetes, including *N. crassa* (Park & Yu 2012). Similar patterns also have been observed in fungal sexual reproduction. Fruiting bodies are extremely complex morphological structures which exhibit high phenotypic diversity regulated by polygenic architecture in basidiomycetes (Virágh et al. 2022, Nowrousian 2022) and ascomycetes species including *N. crassa* (Lütkenhaus et al. 2019, Nowrousian 2022, Wang et al. 2014). It is also known that spore size and shape can be highly heritable in certain fungal species (Bever & Morton 1999), but this needs to be investigated further across species.

### Variation of genotype-driven ITV in natural environments

The expression of genotype-associated phenotypes may change across environments through phenotypic plasticity and genotype-by-environment interactions. Assessing this plasticity will therefore be essential to determine how stable these trait differences are, how predictive the observed heritability estimates remain across environmental contexts, and ultimately how much of the measured ITV is likely to persist under natural conditions. For example, mycelial networks are likely to be structurally more complex in three-dimensional environments, where hyphae can explore an additional spatial axis and must navigate heterogeneous pore networks. Consequently, the absolute values of the traits measured here may differ substantially from those expressed in soil. However, comparisons among genotypes may be more robust than their absolute trait values. That is, we expect that their relative positions in trait space will be broadly conserved: genotypes producing comparatively sparse or dense networks in two dimensions should retain these differences in three-dimensional environments, even if the magnitude of the measured traits changes. Future work should therefore prioritize methods that quantify whole-network morphology into three-dimensional space and explicitly test whether genotypic differences observed in two dimensions persist under more realistic conditions. Experiments across gradients of resource availability, spatial heterogeneity, and soil physical structure would further reveal the environmental sensitivity of these traits. Such work would distinguish stable differences among genotypes from environmentally induced plasticity and determine whether mycelial network traits are consistently associated with trade-offs in growth, resource acquisition, survival, or reproduction; the evidence required to place them within a life-history framework.

## Conclusions and future prospects

Patterns of fungal functional diversity have traditionally focused on reproductive traits, such as fruiting-body and spore traits (Abrego et al. 2017, Aguilar-Trigueros et al. 2019, Bässler et al. 2015, Calhim et al. 2018). However, these traits capture only a limited part of fungal functioning and provide little information about the vegetative phase, during which fungi grow, forage, and interact directly with their environment (de Goede *et al*. 2025). This limitation is particularly important because, for many fungi, the mycelium represents the longest-lasting and most prevalent phase of the life cycle, often occurring belowground without conspicuous reproductive structures (Moore et al. 2011).

Our study shows that mycelial morphology traits can be predictable attributes of genotype identity, suggesting that they may provide a link between fungal diversity, fitness, and ecosystem functioning. Establishing how general this link is will require testing mycelial trait variation within and across more species and environments, identifying the genetic mechanisms underlying genotype-associated phenotypes, and determining how variation in network architecture scales to ecosystem processes. Because *N. crassa* belongs to the Ascomycota, the most taxonomically and functionally diverse fungal phylum (Naranjo-Ortiz & Gabaldón 2019) and most abundantly found in terrestrial ecosystems (Eigidi et al. 2019), resolving genotype–phenotype links in this system may provide a foundation for testing their generality across broader fungal diversity. Ultimately, incorporating predictable variation in mycelial morphology into trait-based frameworks will strengthen our ability to link fungal diversity to community assembly and ecosystem functioning.

## Acknowledgments

We thank Márton Fekete for helping with image acquisition of strains and lab work, and Katri Ketola for helping us with cultivating the initial cultures. CAA-T and VVN acknowledge support by Academy Research Fellowship from the Research Council of Finland (RCF 356191) and Finnish Cultural Foundation / Suomen Kulttuurirahasto (under grant decision no.00260192).

## Author contributions

VVN, IK and CAA-T conceived the study. VVN conducted the data acquisition (culturing, microscopy, and image processing) with assistance from CAA-T and MDF. VN conducted the data analysis with inputs from CAA-T, NA and IK. VVN and CAA-T wrote the original manuscript. VVN, NA, IK and CAA-T contributed by writing the final manuscript.

